# SODA: Spatial Omics Data Annex, a browser-based platform for multimodal visualization of spatial omics data

**DOI:** 10.64898/2026.12.23.770282

**Authors:** Jessica Helms, Aldrin Kay Yuen Yim, Risa Nawa, Josh Milbrandt, William Buchser

## Abstract

Spatial omics provides a high-resolution map of complex biological structures that enables the investigation of cellular microenvironments. However, these datasets are difficult to work with as they can span tens of gigabytes, requiring complex computational tools and creating a bottleneck in the sharing of scientific data. Publications make these datasets available, but not necessarily accessible for other investigators to explore and reanalyze. Here we introduce Spatial Omics Data Annex (SODA), a browser-based tool that displays and analyzes tissue images (including multiplexed immunofluorescence and H&E), spatial transcriptomics from eight platforms, single-cell RNA-seq, and Element AVITI24 cell profiling. SODA is designed to make large spatial omics datasets easier to access, share and reuse through browser-based visualization and analysis. SODA uses a data preprocessing pipeline in the browser, cloud storage, and tile pyramiding so that datasets, including multi-GB images, open quickly; for example, a 14.2 GB PhenoCycler-Fusion scan reached a first view in a median of 4.8 seconds on an emulated 50 Mbit/s connection. Hand-drawn regions of up to 50,000 bins can then be clustered in the browser in under 9 seconds (Visium HD; regions above 20,000 bins are clustered on a 10,000-bin sample) and compared gene by gene, and SODA can be linked to publications to make datasets available for further study or serve as a basis for custom data portals. The example portal is shown here: https://sidolans01.mgifive.org/SODA-examples/

## Introduction

Spatial omics tools allow for multi-modal, high-resolution investigation into human tissue, enabling discoveries that have clinical implications for people with complex disorders [1]. There are tradeoffs between the different spatial omics workflows to choose from, however. Spatial transcriptomics measures RNA abundance, whereas spatial proteomics, such as PhenoCycler [2], measures only a chosen panel of protein markers in a tissue. Even in the field of spatial transcriptomics, there are further tradeoffs. Xenium workflows allow for higher resolution but fewer genes available to investigate [3]. Others, such as Visium HD, have lower resolution but the whole transcriptome available to investigate [4]. New technologies aim to bridge these gaps, such as Atera by 10x Genomics, which has both high resolution and an extensive gene panel [5]. However, these new technologies are not yet readily accessible to the broader scientific community, creating a need for simple ways to share and explore these data. When performing an investigation into a biological question, many researchers now use several spatial omics tools on the same or adjacent sections to fully capture the molecular biology of a tissue microenvironment because of these tradeoffs [1, 3]. However, working with these separate workflows requires separate software for each, often from the instrument vendor [6] or desktop tools such as QuPath [7]. The images themselves are also very large: each file can hold tens of gigabytes, with multiple channels at high pixel resolution. For example, one public Visium HD colorectal cancer dataset measures 27 GB, including 16 GB of binned gene counts and an 11 GB H&E image [8]. These large amounts of data are necessary for biological detail but require programming skills or specialized software to analyze.

A variety of tools have made it easier to work with spatial data. OMERO serves large images from an installed central server [9], whereas browser viewers built on the Viv library, such as Avivator and Vitessce, stream large images without any installation [10, 11]. Vitessce and TissUUmaps overlay transcriptomic and single-cell data on the image [11–13]. However, these tools mainly display analyses that were computed beforehand. Figure 1 and Supplementary Figure 1 summarize the data types and analyses supported by these tools.

**Figure 1.**
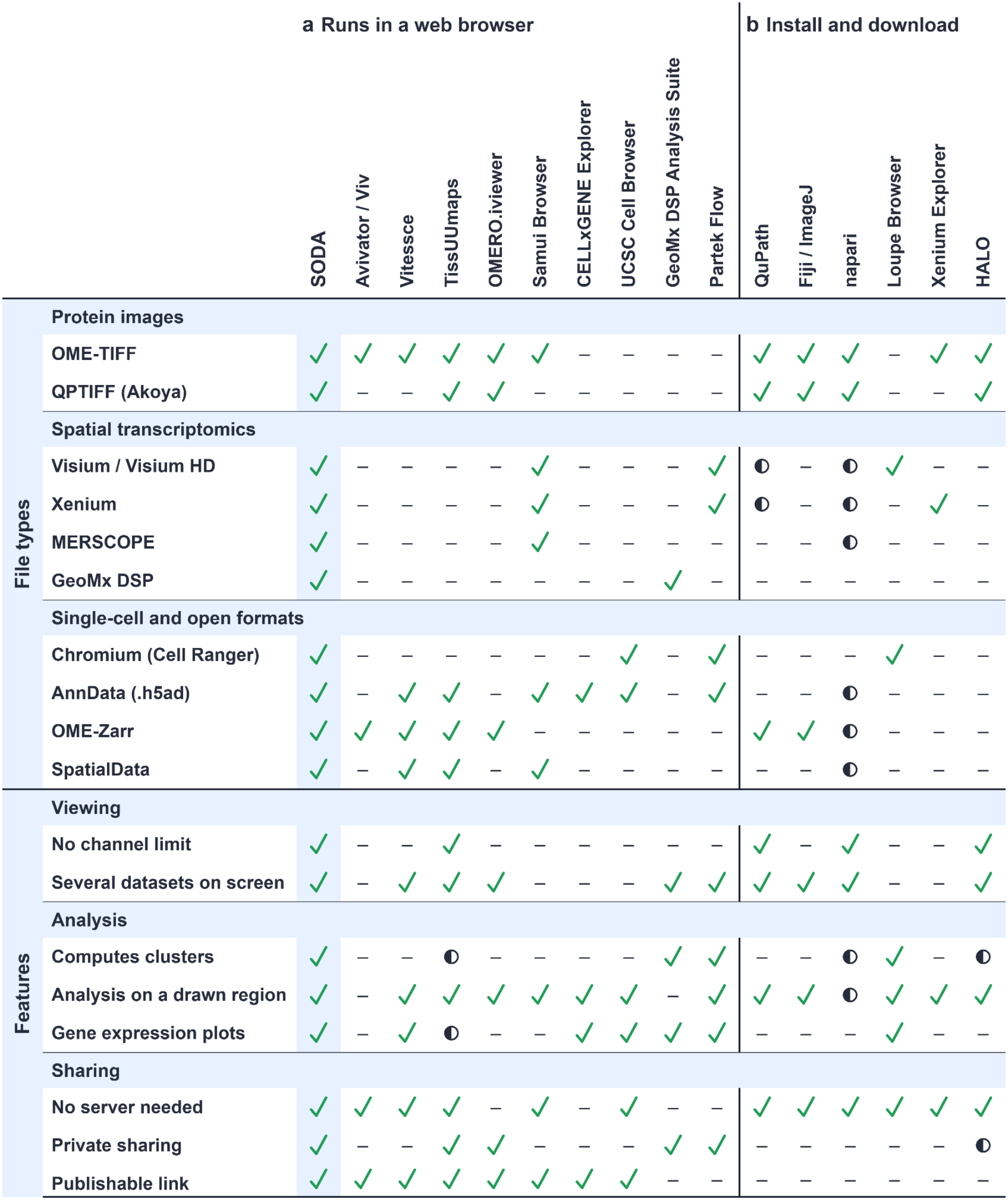
Data types and features supported by SODA and 15 other spatial omics viewers, scored in November 2026 and updated in December 2026. Each column is a tool and each row is a file type or feature. (a) SODA and nine other tools that run in a web browser. (b) Six tools that are downloaded and installed. A check means the tool supports the file type or feature out of the box, including when it has limits; a half circle means it needs a plugin or a separately licensed module or server; a dash means it does not have that feature, needs conversion with another tool, or it is not in the tool’s documentation or code. CosMx, Stereo-seq, Atera and Element AVITI24 rows and 13 more viewers are in Supplementary Figure 1. How each tool was scored is in Methods (Viewer comparison), and Supplementary Table 1 gives the limit behind each check and the reason for each dash where a tool comes close. References: [6, 7, 9–37] (**Figure 1** and **Supplementary Figure 1**)

To address gaps in the field, we introduce Spatial Omics Data Annex (SODA), a browser-based tool for displaying and analyzing large spatial omics datasets across modalities. Designed for datasets associated with publications, SODA makes spatial proteomics and transcriptomics accessible through a web link without requiring users to install an application. Even when the files are public, other investigators may need specialized software to explore them. A link from the publication lets readers examine the entire section in SODA and ask questions beyond those addressed in the original study.

## Results

### Comparison with other viewers

We asked how readily another investigator could open a published spatial omics dataset, identify regions of interest and compare gene expression between them. We compared SODA with 15 other spatial omics viewers on 10 file types and 8 features (Figure 1; Supplementary Figure 1 adds CosMx, Stereo-seq, Atera and Element AVITI24, for 14 file types). In this comparison, SODA read all 10 file types, displayed channels without a fixed limit, and computed clusters in the browser. Other tools differed in their format support and deployment requirements. Vitessce displays protein, transcriptomic and single-cell data with precomputed embeddings and clusters but leaves embedding and clustering to other software [11], and TissUUmaps clusters only through a plugin [13]. Samui Browser displays large images with spot or cell data and counts spots or cells in a drawn region. Partek Flow computes clusters and differential expression on a server requiring user accounts.

The matrix summarizes selected criteria and should not be interpreted as a measure of overall performance or suitability.

### Exploring a published dataset from a link

We began with a public Visium HD dataset from a human colorectal cancer section on the SODA examples site (Figure 2, panel 1). Anyone with the link to a SODA site can browse its datasets, search them by name or type, and open them directly in the browser, without installing software or downloading the entire dataset.

**Figure 2.**
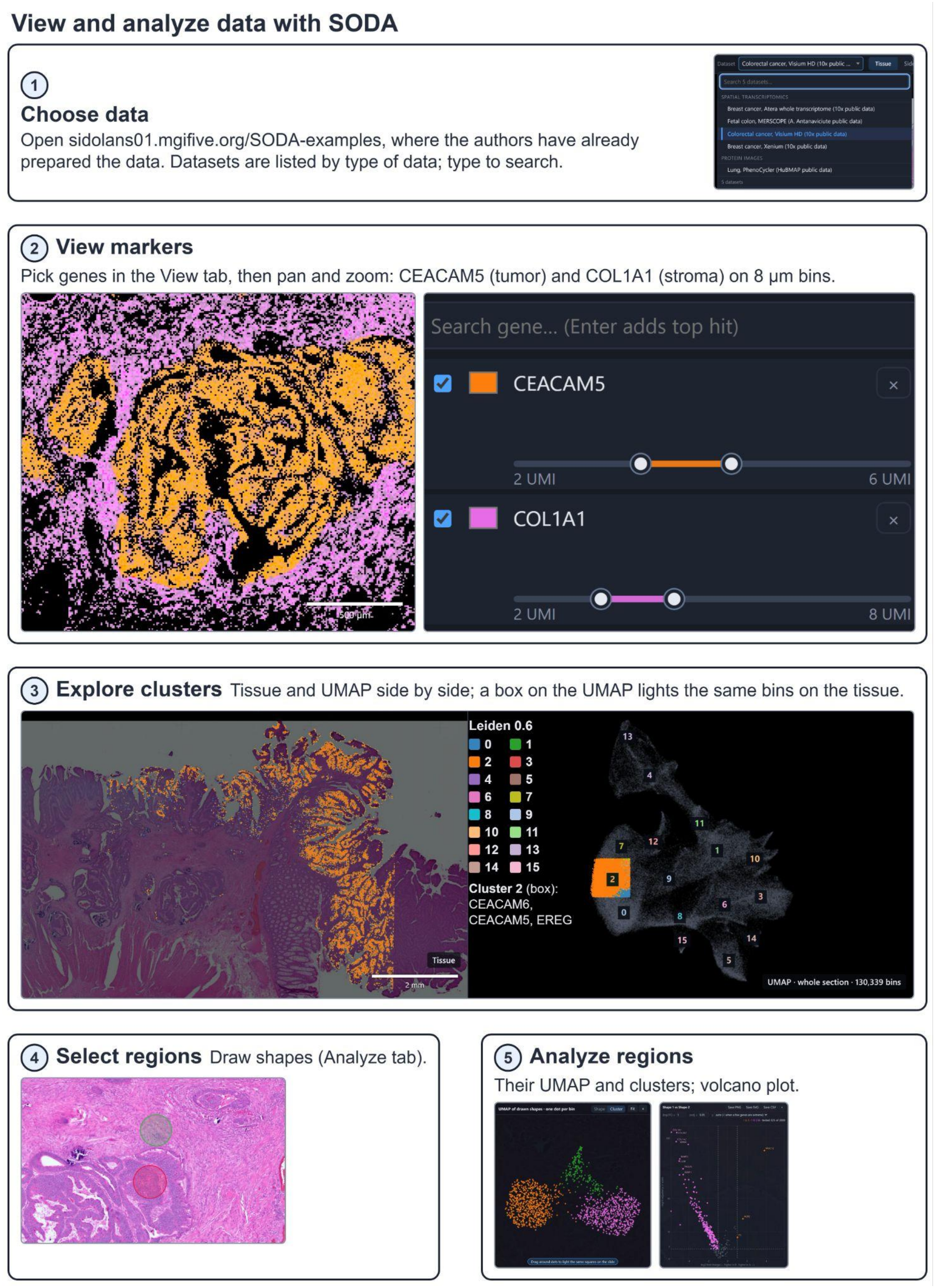
Viewing and analyzing data in a SODA deployment. (1) We opened the public examples site (https://sidolans01.mgifive.org/SODA-examples/), where the authors had prepared the data, and selected the colorectal cancer dataset. (2) In the View tab, we selected two genes. Here, CEACAM5 (tumor epithelium) and COL1A1 (stroma) are shown on the 8 µm bins. (3) The tissue and the whole-section UMAP can be shown side by side, and bins selected in one are highlighted in the other. The 16 µm bins are colored by Leiden clusters (resolution 0.6, 16 clusters), and the box on the UMAP contains mostly bins from cluster 2, whose top genes are CEACAM6, CEACAM5 and EREG. (4) In the Analyze tab, we outlined two regions. Here, one circle sits in a tumor nest and the other in the stroma beside it. (5) The two regions share one UMAP and one set of Leiden clusters, computed in the browser rather than on a server. A volcano plot then compares the two regions gene by gene, on the 2,000 most variable genes plus user-selected genes (Wilcoxon rank-sum test with Benjamini–Hochberg correction; cutoffs | log2 fold change| ≥ 1 and adjusted p ≤ 0.05). Panels 2 to 5 show the public 10x Genomics Visium HD human colorectal cancer dataset in SODA 0.12.1.

### Viewing whole sections

SODA displays the distribution of selected transcripts or stains across whole sections, with pan and zoom down to full resolution. Although the prepared Visium HD dataset occupied 7.1 GB, the browser transferred only 13.5 MB to display it (Supplementary Table 2). **Supplementary Figure 2** shows larger views of five examples, including the Atera dataset, with segmentations and other colorings. To find a tumor nest and the stroma around it, we displayed CEACAM5 and COL1A1 across the colorectal cancer section; CEACAM5 marked the tumor epithelium and COL1A1 the stroma (Figure 2, panel 2).

### Linking tissue and UMAP

The tissue image and its whole-section UMAP embedding appear side by side. Linked selection highlights corresponding bins in both views, allowing clusters to be inspected in spatial context. When we boxed a group of 16 µm bins in the whole-section UMAP, the same bins were highlighted on the tissue (Figure 2, panel 3); 13,212 of the 14,463 selected bins belonged to Leiden cluster 2, whose top genes were CEACAM6, CEACAM5 and EREG.

### Analyzing selected regions

SODA computes one UMAP embedding and one set of Leiden clusters in the browser for bins within all selected regions. Large regions are analyzed using a seeded sample (Methods). For a region of 10,000 bins, the UMAP and Leiden clusters took a median of 7.1 seconds **(Supplementary Table 2**). On six public layers from five datasets, browser clusters agreed with those of the Python packages umap-learn and leidenalg about as well as either package agreed with itself when rerun with a different seed (median adjusted Rand index 0.59 to 0.87 between the two, 0.55 to 0.89 between seeds; normalized mutual information 0.72 to 0.87 between the two), and, on four of these datasets, the sample agreed with clustering every bin nearly as well (**Supplementary Figure 3**). In the colorectal cancer section, we outlined a tumor nest and the stroma beside it (**Figure 2, panel 4**). Clustering the 1,427 bins of both regions together gave three clusters, with top genes MUC12 and S100A6; COL1A1, COL3A1 and SFRP4; and A2M, AQP1 and PECAM1 (panel 5). Regions or clusters can be compared in a volcano plot using the section’s 2,000 most variable genes and user-selected genes; heatmaps, dot plots and violin plots offer additional linked views. Between the two regions, 236 of the 325 genes tested were significantly higher in the stroma (|log2 fold change| ≥ 1, adjusted p ≤ 0.05), including COL1A1, COL3A1, COL1A2 and SPARC, and 3 were significantly higher in the tumor nest: MUC12, AGR2 and F3 (Figure 2, panel 5). COL1A1, the most significant gene, had a log2 fold change of 5.8 toward the stroma, and MUC12 one of 3.8 toward the tumor nest. These comparisons are exploratory. The volcano plot can be saved as a PNG or SVG image and its results as a CSV file. Selected regions and settings can be saved in a JSON file to rerun the analysis, and a copied link reopens the dataset at the same view so that a collaborator can explore it.

### Hosting data online

Spatial omics projects often hold data from several instruments, and each instrument has its own output format. On the protein side, SODA reads PhenoCycler QPTIFF, OME-TIFF, one TIFF per marker, or Element AVITI24 cell profiling output, and on the transcript side, it reads eight spatial transcriptomics platforms (Visium, Visium HD, Xenium, Atera, CosMx, MERSCOPE, Stereo-seq and GeoMx DSP), as well as single-cell RNA-seq with a precomputed UMAP (for example, Cell Ranger 3.1 or later output) and the open formats AnnData [38, 39], OME-Zarr [40] and SpatialData [41]. Hosting a dataset involves six steps (**Figure 3**). To make the public MERSCOPE sample available to other investigators, we hosted a copy of the SODA template on GitHub Pages (Figure 3, panel 1); other web hosts also work. We then prepared the data in the site’s Prepare tab (panel 2). The *Prepare* tab recognizes each dataset’s type from its file names and headers, and stops and lists the choices when it is not sure. We uploaded the export folder to cloud storage (panels 3 and 4) and entered the storage folder’s address in one settings file, config.js (panel 5). There is no server or database to install, so collaborators need nothing but the link. A sequencing or imaging core could also prepare and host the data for an investigator and send them the link. Investigators can open a prepared folder on their own computer in any SODA page, without uploading it or setting up a website. To let collaborators explore the data independently through a link, the investigator hosts the folder online. A site hosted on Azure can also be password protected, so that protected datasets can be shared before publication.

**Figure 3.**
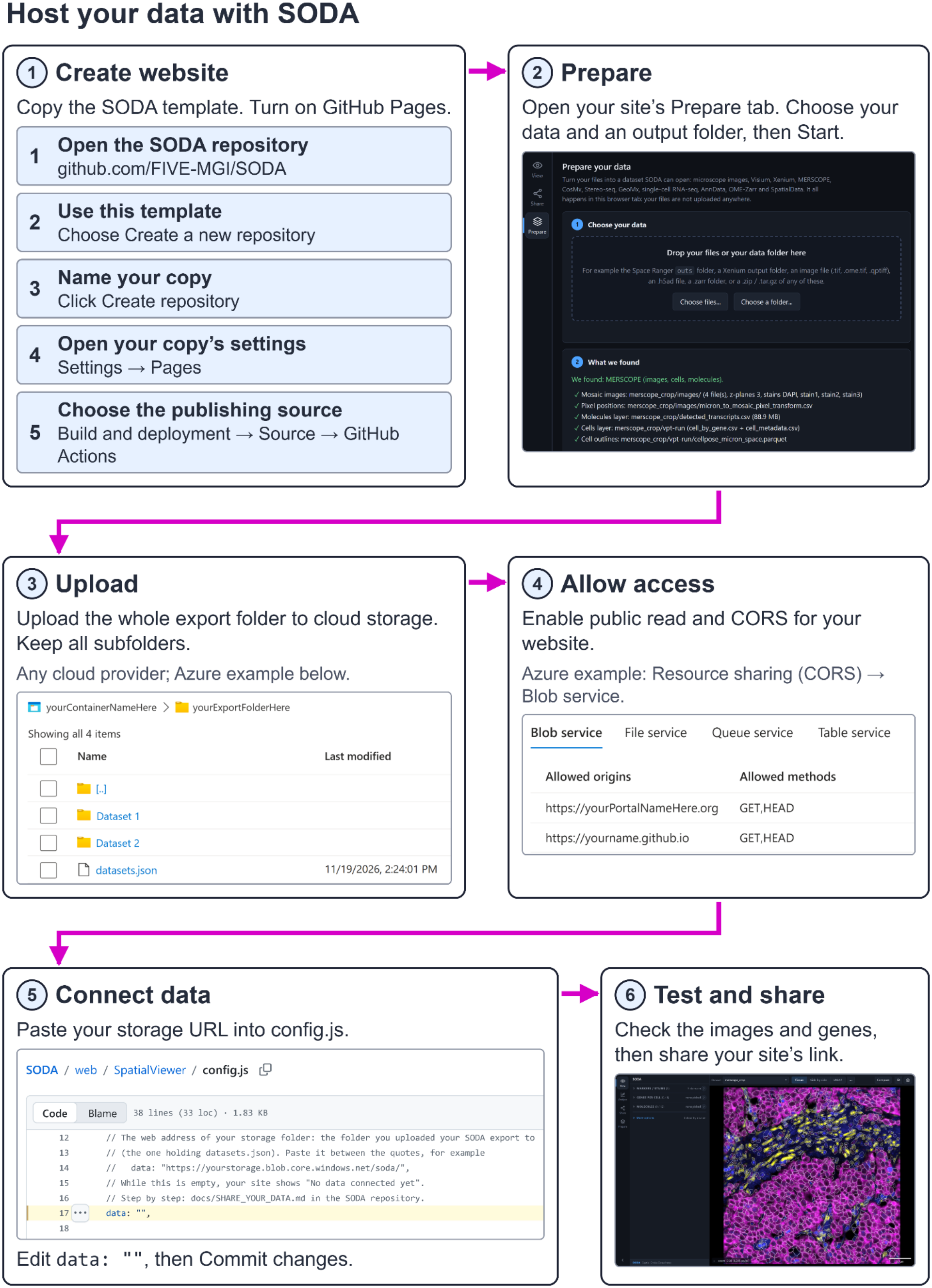
An example of hosting data with SODA. (1) We copied the SODA template on GitHub (github.com/FIVE-MGI/SODA) and turned on GitHub Pages with GitHub Actions as the source. (2) In the site’s Prepare tab, we selected the MERSCOPE data and an output folder, then clicked Start. SODA wrote the export folder in the browser (Chrome or Edge on a computer). (3) We uploaded the whole export folder, with all of its subfolders, to cloud storage. (4) We turned on public read access and allowed the website’s address in the storage’s cross-origin resource sharing (CORS) settings. Panels 3 and 4 show Microsoft Azure Blob Storage; any storage that gives public file addresses and supports CORS works. (5) We entered the storage folder’s address in config.js, the one file edited, and committed the change. (6) The site opened the data in a current web browser (Google Chrome recommended). We checked that the images and gene expression data displayed correctly before sharing the link. Additional documentation is in the repository (https://github.com/FIVE-MGI/SODA/blob/main/docs/SHARE_YOUR_DATA.md). The example used is the public Vizgen MERSCOPE sample (Zenodo 7852005, “Vizgen small data sample”, CC BY 4.0), a cropped region with 1,179 cells and 500 genes.

### Speed

We timed preparing, opening and analyzing one public dataset per platform on one workstation (Figure 4; Supplementary Table 2). Preparing with the Prepare tab’s code took 0.4 to 62 minutes per dataset and never used more than 2.6 GiB of memory, including a 14.2 GB PhenoCycler-Fusion scan and the whole-transcriptome Atera dataset (Figure 4b). Because SODA fetches only the tiles and genes on screen, opening a dataset downloaded 3.8 to 20.5 MB, whatever its size, and the five public examples reached a first view in a median of 1.3 to 1.8 seconds from a local server and 2.9 to 4.8 seconds on an emulated 50 Mbit/s connection (Figure 4a). A drawn region of 1,000 bins got its UMAP and Leiden clusters in a median of 1.7 seconds, and one of 50,000 bins in 8.6 seconds, because regions above 20,000 bins are computed on a 10,000-bin sample (Figure 4c).

**Figure 4.**
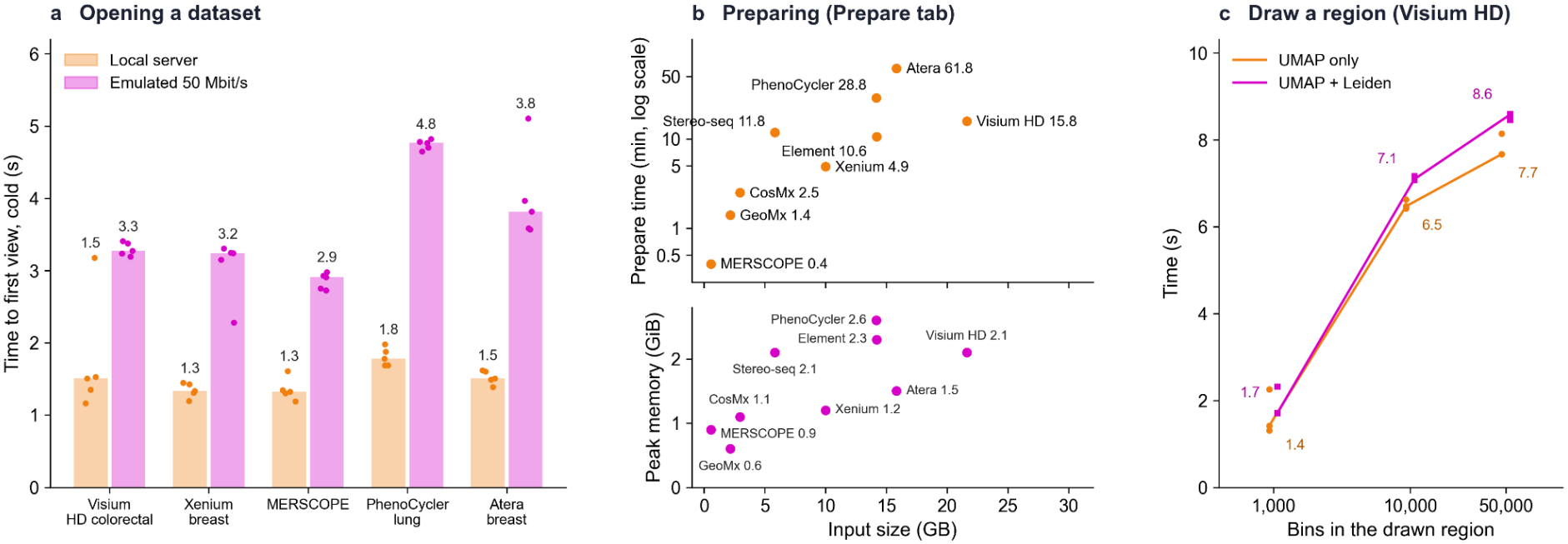
Speed of preparing, opening and analyzing public datasets in SODA 0.12.0 on one workstation. Preparing scales to whole-transcriptome data, and opening takes seconds whatever the dataset size. (a) Time to the first view of each of the five public examples, from a local server and on an emulated 50 Mbit/s connection, with a fresh browser each time; bars are medians of five runs and dots are single runs. (b) Time to prepare with the Prepare tab’s code (run with Node.js; log scale) and peak memory for one dataset per platform, against input size (total size of the input files given to the Prepare tab). (c) Time to compute the UMAP alone or with Leiden clusters for drawn regions of about 1,000, 10,000 and 50,000 bins on the Visium HD 8 µm layer; lines join medians of three runs. Regions above 20,000 bins are computed on a 10,000-bin sample. Conditions are in Supplementary Table 2.

## Discussion

Advances in spatial omics have enabled increasingly detailed characterization of the molecular and cellular organization of tissues. However, the biological information contained within these datasets often extends well beyond the scope of the original study. Although public deposition has become an integral part of scientific publishing, data availability does not necessarily translate into accessibility. The computational resources, specialized software and technical expertise required to explore spatial omics datasets remain barriers to their broader utilization.

SODA addresses these challenges by combining progressive retrieval of image and molecular data with browser-based computation, allowing users to explore large tissue sections and perform regional analyses without downloading the complete dataset. Distribution of prepared datasets as static files further reduces the infrastructure required to maintain an interactive data resource. This architecture may be particularly useful for individual laboratories, core facilities and research consortia seeking to disseminate spatial omics datasets, although preparation, storage and long-term hosting remain considerations for data providers. The analyses of drawn regions are meant for exploration: regions above 20,000 bins are clustered on a sample, browser clusters differ from those of the Python implementations about as much as reruns with a different seed, and the volcano plots do not account for spatial autocorrelation. Agreement was measured at fixed resolutions; with the default automatic resolution, the sample and the full run can choose different numbers of clusters, and the browser often finds one or two more clusters than leidenalg at the same resolution (about six more on the 46-channel PhenoCycler-Fusion layer).

An important application of SODA is its potential to extend the scientific utility of published datasets. Conventional publications necessarily present selected regions, molecular markers and analytical results that support the central findings of a study. Access to complete tissue sections allows readers to examine these findings within their broader anatomical context, assess spatial heterogeneity and investigate biological questions beyond the original study. Given the substantial investment associated with tissue acquisition and spatial molecular profiling, facilitating data reuse may further increase the scientific return of individual experiments.

As spatial omics technologies continue to expand in scale and diversity, the ability to share and interrogate the resulting data will become increasingly important. Future development of SODA will include built-in cell segmentation for multiplexed protein images. Investigators could then annotate missed or merged cells directly on the image and use those examples to refine the segmentation, building on our simulation-based segmentation work [42]. We also plan to align images from adjacent sections profiled with different assays, so that their measurements can be combined in one SODA dataset.

## Methods

### Repository and data preparation

SODA 0.12.2 and the website template are open source (AGPL-3.0-or-later) at https://github.com/FIVE-MGI/SODA. The *Prepare* tab writes the same files as SODA’s optional Python pipeline (for users who prefer to prepare data outside the browser), except that the UMAP and clusters come from JavaScript implementations (described below). All figures and timings use public data, and five of the datasets can be opened at https://sidolans01.mgifive.org/SODA-examples/. Preparation was timed once per dataset with the Prepare tab’s code, run from the command line with Node.js. Opening (median of five runs) and Draw a region (median of three runs) were timed with SODA 0.12.0 in headless Chromium. Conditions are in Supplementary Table 2, and the steps in the repository’s REPRODUCE.md.

### Hosting without a server

A SODA export is a folder of static files, and the website is a second set of static files on any web host. No code runs on a server, except one small function that checks the password if a site uses that option: the browser fetches only the image tiles on screen and reads one gene at a time from a gene pack with HTTP Range requests. The storage therefore only has to allow public reads and cross-origin (CORS) GET and HEAD requests from the website’s address, and any host that answers Range requests works, including Azure Blob Storage, Amazon S3, Google Cloud Storage, and GitHub Pages (up to 1 GB).

### Data format

The Prepare tab converts each image into a pyramid of 1,024-pixel tiles, one 8-bit grayscale tile per channel, and packs each gene’s values into files of about 64 MB from which the browser reads one gene at a time.

### UMAP and Leiden clustering

When a dataset is prepared, bins or cells with at least 10 counts are normalized (log1p of counts per 10,000), and the 2,000 most variable genes are z-scored, clipped at 10, and reduced to 30 principal components. Protein images are first summarized per 16 µm square, or per cell when a segmentation is supplied (background-subtracted and asinh-scaled, or centered log-ratios with 10 or more markers), and go through the same steps with 15 principal components. These feed a UMAP embedding [43] (umap-js [44]; 15 neighbors, minimum distance 0.3) and Leiden clustering [45] (SODA’s own JavaScript implementation) at resolutions 0.3, 0.6 and 1.0; SODA keeps the resolution between 0.1 and 1.2 whose clusters are most stable across repeated seeds and subsamples. Layers of more than 200,000 squares, such as the 1.13-million-square PhenoCycler-Fusion layer, are fitted on a seeded sample of 200,000 squares, and each other square takes the most common cluster of its 15 nearest sampled squares. Drawn regions of up to 50,000 bins (20,000 on a phone or tablet) are analyzed the same way in the browser, with 20 principal components for 1,000 to 5,000 bins, 15 principal components and 10 neighbors below 1,000 bins, and a seeded 10,000-bin sample above 20,000 bins, with the other bins placed by their nearest sampled neighbors. SODA’s Python pipeline uses umap-learn [46] and leidenalg [47] instead; its results differ about as much as reruns of either tool with a different seed. We compared the two (umap-learn 0.6.0 and leidenalg 0.12.0 against umap-js 1.4.0 and SODA’s Leiden from version 0.12.0, run in Node.js) on six public layers (MERSCOPE, Xenium, Visium HD at 16 and 8 µm, Atera, and PhenoCycler-Fusion at 16 µm) with the settings and sampling above, seeds 1 to 5 and 42 at each resolution, and five random 80% subsets. Each tool started from its own principal components, which were nearly identical (distances between bins differed by a median of 2 × 10^−6^ or less). Drawn regions were also run in the SODA page in Chromium, with the default 10,000-bin sample and on every bin. Clusterings were compared with the adjusted Rand index and normalized mutual information (scikit-learn), and UMAP layouts with trustworthiness (15 neighbors, against the principal components, 5,000 random bins).

### Statistics

Volcano plots compare two drawn shapes or clusters gene by gene with a tie-corrected Wilcoxon rank-sum test [48] and Benjamini–Hochberg correction [49], on the section’s 2,000 most variable genes plus user-selected genes, among those detected in at least 5% of bins in either group. The log2 fold change is computed on mean counts per 10,000 with a pseudocount of 1, and the default cutoffs are |log2 fold change| ≥ 1 and adjusted p ≤ 0.05.

### Viewer comparison

File types are each platform’s standard output or an open format. Support that needs a third-party plugin or a separately licensed module is shown with a half circle and does not count toward a tool’s total. Support that needs conversion of the data with another tool is scored as a dash, whereas conversion with software that comes with the tool counts as support. A file type or feature not mentioned in a tool’s documentation or source code is also marked as a dash. For No channel limit, a cap on the number of image channels shown at once that is stated in a tool’s documentation or code is scored as a dash; no stated cap, or only a note about graphics hardware, is scored as a check. Browser tools were tested by hand on their public demonstrations in November 2026, except Partek Flow and the GeoMx DSP Analysis Suite (Figure 1) and Cytomine, Cirrocumulus, Latch Plots and BioTuring SpatialX (Supplementary Figure 1), which have no public demonstration and were scored from their documentation. Free desktop tools were scored from their documentation and, where they could be scripted, from scripted tests; napari was scored as version 0.10.0; TissUUmaps was scored as version 3 together with the 4.0 beta (4.0.0-beta.4, 27 November 2026). HALO and Partek Flow are commercial and were scored from vendor documentation and published papers. The GeoMx DSP Analysis Suite is served by the GeoMx instrument and opened in a web browser by users with an instrument account; it was scored from the vendor’s user manual (version 2.5) and its Operation Guide for Service Providers (2020). File-type support was taken from each tool’s documentation; SODA’s was checked against its source code (version 0.12.2). The Atera and Element AVITI24 rows of Supplementary Figure 1 were added on 7 December 2026 from each tool’s documentation and code; the other rows were not retested.

## Code and data availability

SODA’s code is public at https://github.com/FIVE-MGI/SODA under the GNU Affero General Public License version 3 or later (AGPL-3.0-or-later); this paper describes version 0.12.2. The repository includes the notebook, the website template, the automated tests, and REPRODUCE.md, which lists the commands that reproduce each SODA timing in this paper.

The data shown or timed in this paper are public; each dataset is listed here with its source and licence. **Figure 2** and **Supplementary Table 2** use the 10x Genomics Visium HD human colorectal cancer dataset (https://www.10xgenomics.com/datasets/visium-hd-cytassist-gene-expression-libraries-of-human-crc-v4; CC BY 4.0) [8]. **Figure 3** uses the Vizgen MERSCOPE small data sample deposited on Zenodo by Q. Blampey (https://zenodo.org/records/7852005; CC BY 4.0) [50]. Supplementary Table 2 also uses the 10x Genomics Xenium human breast cancer dataset, replicate 1 (https://www.10xgenomics.com/products/xenium-in-situ/preview-dataset-human-breast; CC BY 4.0) [3, 51], from its raw output (Xenium Onboard Analysis 1.0.1); the HuBMAP human lung PhenoCycler-Fusion dataset HBM274.QXJB.759 (doi:10.35079/HBM274.QXJB.759; CC BY 4.0) [52]; the MERSCOPE fetal colon sample AAN4 from the human fetal and pediatric colon dataset of A. Antanaviciute (https://zenodo.org/records/19450420; CC BY 4.0) [53]; the NanoString CosMx lung cancer dataset Lung9_Rep1 (https://brukerspatialbiology.com/products/cosmx-spatial-molecular-imager/ffpe-dataset/nsclc-ffpe-dataset/; no licence stated, Bruker Spatial Biology terms of use) [54]; the STOmics Stereo-seq mouse brain chip C04042E3 (https://www.stomics.tech/col1317; no licence stated, STOmics terms of use) [55]; and the NanoString GeoMx Spatial Organ Atlas mouse embryo E11 (https://brukerspatialbiology.com/products/geomx-digital-spatial-profiler/spatial-organ-atlas/mouse-development/; no licence stated, Bruker Spatial Biology terms of use) [56]. The Atera and Element readers were tested on the 10x Genomics Atera whole transcriptome preview, FFPE human breast cancer (https://www.10xgenomics.com/datasets/atera-wta-ffpe-human-breast-cancer; CC BY 4.0) [5], and the Element Biosciences Teton Atlas optical pooled screening dataset of A549 cells (https://www.elementbiosciences.com/resources/teton-atlas-with-direct-in-sample-sequencing-optical-pooled-screening-a549-cells; free after registration, no licence stated) [57]. Supplementary Figure 2 shows the Visium HD, Xenium, PhenoCycler-Fusion and fetal colon MERSCOPE and Atera exports, which can be viewed at https://sidolans01.mgifive.org/SODA-examples/; the CosMx, Stereo-seq, GeoMx DSP and Element exports are not shared there, because their providers give no licence to share them. The results published here are in whole or in part based upon data generated by the NIH HuBMAP Program (https://hubmapconsortium.org) [58]. All human data used here are public and de-identified.

## Acknowledgements

Funding: This work was supported by the McDonnell Genome Institute at WashU. We thank the WU-SMAC team (PI Joseph Dougherty) and Jeffrey Milbrandt, Robi Mitra and Robert W. Gereau of the WashU U19 team for additional support and resources, and Emma F. Jones and Joseph Dougherty for helping us think through the design of SODA. We also thank the Genome Technology Access Center (GTAC) at the McDonnell Genome Institute for their support.

