## Supplementary Figures for "SODA: Spatial Omics Data Annex, a browser-based platform for multimodal visualization of spatial omics data"

### Supplementary figures and tables

#### Supplementary Figure 1

| | | a Runs in a web browser | | | | | | | | | | | | | | | |
|---|---|---|---|---|---|---|---|---|---|---|---|---|---|---|---|---|---|
| | | SODA | Avivator / Viv | Vizarr | Vitessce | Minerva Story | TissUUmaps | OMERO.iviewer | Cytomine | Samui Browser | CELLxGENE Explorer | UCSC Cell Browser | Cirrocumulus | GeoMx DSP Analysis Suite | Latch Plots | Partek Flow | BioTuring SpatialX |
| **File types** | **Protein images** | | | | | | | | | | | | | | | | |
| | OME-TIFF | ✓ | ✓ | ✓ | ✓ | ✓ | ✓ | ✓ | ✓ | ✓ | – | – | – | – | – | – | ✓ |
| | QPTIFF (Akoya) | ✓ | – | – | – | – | ✓ | ✓ | – | – | – | – | – | – | – | – | ✓ |
| | **Spatial transcriptomics** | | | | | | | | | | | | | | | | |
| | Visium / Visium HD | ✓ | – | – | – | – | – | – | – | ✓ | – | – | ✓ | – | – | ✓ | ✓ |
| | Xenium | ✓ | – | – | – | – | – | – | – | ✓ | – | – | ✓ | – | ✓ | ✓ | ✓ |
| | CosMx | ✓ | – | – | – | – | – | – | – | ✓ | – | – | – | – | ✓ | ✓ | ✓ |
| | MERSCOPE | ✓ | – | – | – | – | – | – | – | ✓ | – | – | – | – | ✓ | – | ✓ |
| | Stereo-seq | ✓ | – | – | – | – | – | – | – | – | – | – | – | – | – | – | – |
| | Atera (10x) | ✓ | – | – | – | – | – | – | – | – | – | – | – | – | – | – | ✓ |
| | AVITI24 (Element) | ✓ | – | – | – | – | – | – | – | – | – | – | – | – | – | – | – |
| | GeoMx DSP | ✓ | – | – | – | – | – | – | – | – | – | – | – | ✓ | – | – | – |
| | **Single-cell and open formats** | | | | | | | | | | | | | | | | |
| | Chromium (Cell Ranger) | ✓ | – | – | – | – | – | – | – | – | – | ✓ | ✓ | – | – | ✓ | – |
| | AnnData (.h5ad) | ✓ | – | – | ✓ | – | ✓ | – | – | ✓ | ✓ | ✓ | ✓ | – | ✓ | ✓ | ✓ |
| | OME-Zarr | ✓ | ✓ | ✓ | ✓ | – | ✓ | ✓ | – | – | – | – | – | – | – | – | – |
| | SpatialData | ✓ | – | – | ✓ | – | ✓ | – | – | ✓ | – | – | – | – | – | – | ✓ |
| **Features** | **Viewing** | | | | | | | | | | | | | | | | |
| | No channel limit | ✓ | – | – | – | ✓ | ✓ | – | – | – | – | – | – | – | – | – | ✓ |
| | Several datasets on screen | ✓ | – | – | ✓ | – | ✓ | ✓ | ✓ | – | – | – | – | ✓ | ✓ | ✓ | ✓ |
| | **Analysis** | | | | | | | | | | | | | | | | |
| | Computes clusters | ✓ | – | – | – | – | ◐ | – | – | – | – | – | – | ✓ | ✓ | ✓ | ✓ |
| | Analysis on a drawn region | ✓ | – | – | ✓ | – | ✓ | ✓ | ✓ | ✓ | ✓ | ✓ | ✓ | – | ✓ | ✓ | ✓ |
| | Gene expression plots | ✓ | – | – | ✓ | – | ◐ | – | – | – | ✓ | ✓ | ✓ | ✓ | ✓ | ✓ | – |
| | **Sharing** | | | | | | | | | | | | | | | | |
| | No server needed | ✓ | ✓ | ✓ | ✓ | ✓ | ✓ | – | – | ✓ | – | ✓ | ✓ | – | – | – | – |
| | Private sharing | ✓ | – | – | – | – | ✓ | ✓ | ✓ | – | – | – | ✓ | ✓ | ✓ | ✓ | – |
| | Publishable link | ✓ | ✓ | ✓ | ✓ | ✓ | ✓ | ✓ | – | ✓ | ✓ | ✓ | ✓ | – | – | – | – |

| | | b Install and download | | | | | | | | | | | | |
|---|---|---|---|---|---|---|---|---|---|---|---|---|---|---|
| | | QuPath | Fiji / ImageJ | napari | Icy | Mantis Viewer | Phenochart | Loupe Browser | Xenium Explorer | inForm | HALO | Visiopharm | Imaris | arivis Pro |
| **File types** | **Protein images** | | | | | | | | | | | | | |
| | OME-TIFF | ✓ | ✓ | ✓ | ✓ | – | – | – | ✓ | – | ✓ | ✓ | ✓ | ✓ |
| | QPTIFF (Akoya) | ✓ | ✓ | ✓ | ✓ | – | ✓ | – | – | ✓ | ✓ | ✓ | – | ✓ |
| | **Spatial transcriptomics** | | | | | | | | | | | | | |
| | Visium / Visium HD | ◐ | – | ◐ | – | – | – | ✓ | – | – | – | ✓ | – | – |
| | Xenium | ◐ | – | ◐ | – | – | – | – | ✓ | – | – | – | – | – |
| | CosMx | ◐ | – | ◐ | – | – | – | – | – | – | – | – | – | – |
| | MERSCOPE | – | – | ◐ | – | – | – | – | – | – | – | – | – | – |
| | Stereo-seq | – | – | ◐ | – | – | – | – | – | – | – | – | – | – |
| | Atera (10x) | – | – | – | – | – | – | – | ✓ | – | – | – | – | – |
| | AVITI24 (Element) | – | – | ◐ | – | – | – | – | – | – | – | – | – | – |
| | GeoMx DSP | – | – | – | – | – | – | – | – | – | – | – | – | – |
| | **Single-cell and open formats** | | | | | | | | | | | | | |
| | Chromium (Cell Ranger) | – | – | – | – | – | – | ✓ | – | – | – | – | – | – |
| | AnnData (.h5ad) | – | – | ◐ | – | – | – | – | – | – | – | – | – | – |
| | OME-Zarr | ✓ | ✓ | ◐ | – | – | – | – | – | – | – | – | – | – |
| | SpatialData | – | – | ◐ | – | – | – | – | – | – | – | – | – | – |
| **Features** | **Viewing** | | | | | | | | | | | | | |
| | No channel limit | ✓ | – | ✓ | ✓ | – | – | – | – | – | ✓ | ✓ | ✓ | – |
| | Several datasets on screen | ✓ | ✓ | ✓ | ✓ | – | – | – | – | ✓ | ✓ | ✓ | ✓ | ✓ |
| | **Analysis** | | | | | | | | | | | | | |
| | Computes clusters | – | – | ◐ | – | – | – | ✓ | – | – | ◐ | ◐ | – | – |
| | Analysis on a drawn region | ✓ | ✓ | ◐ | ✓ | ✓ | – | ✓ | ✓ | ✓ | ✓ | ✓ | ✓ | ✓ |
| | Gene expression plots | – | – | – | – | – | – | ✓ | – | – | – | – | – | – |
| | **Sharing** | | | | | | | | | | | | | |
| | No server needed | ✓ | ✓ | ✓ | ✓ | ✓ | ✓ | ✓ | ✓ | ✓ | ✓ | ✓ | ✓ | ✓ |
| | Private sharing | – | – | – | – | – | – | – | – | – | ◐ | – | – | ◐ |
| | Publishable link | – | – | – | – | – | – | – | – | – | – | – | – | – |

**Supplementary Figure 1**. Full comparison of SODA and 28 other spatial omics viewers. The same comparison as **Figure 1**, plus the CosMx, Stereo-seq, Atera and Element AVITI24 rows and 13 viewers left out of **Figure 1** to save space: Vizarr, Minerva Story, Cytomine, Cirrocumulus, Latch Plots, Icy, Mantis

Viewer, Phenochart, inForm, Visiopharm, Imaris, arivis Pro and BioTuring SpatialX, which reads 9 of the 14 file types but has only 4 of the 8 features. Scoring and sources are as in Figure 1 and Methods (Viewer comparison). The Atera and Element AVITI24 rows were added on 7 December 2026 (BioTuring SpatialX's Atera cell was updated on 23 December 2026); the other rows were scored in November 2026. Tools without a public demonstration, and commercial tools (inForm, Visiopharm, Imaris, arivis Pro), were scored from their documentation.

#### Supplementary Table 1

**Supplementary Table 1**. Why a cell in **Figure 1** or **Supplementary Figure 1** is yes with a limit, plugin or add-on, or no although the tool comes close. Rule: yes (check) = SODA or the tool itself does it out of the box, including with a limit; plugin or add-on (half circle) = only with a third-party plugin or extension, or a separately licensed add-on, module or server, and not counted as yes; no (dash) = not supported, including only after converting the data with another tool, or not documented.

| Tool | Group | Feature or file type | Limit or reason | Basis | Source |
| --- | --- | --- | --- | --- | --- |
| SODA | Single-cell and open formats | SpatialData | Yes (limit): Reads SpatialData tables placed on shapes; refuses a table whose region is a segmentation mask (labels element). | code | SODA code: web/SpatialViewer/stdformats.py |
| Avivator / Viv | Sharing | Publishable link | Yes (limit): The link carries only the image URL; channels, colours, contrast and view position are not saved in it. | tested by hand (Nov 2026) | https://avivator.gehlenborglab.org |
| Vizarr | Viewing | Several datasets on screen | No: Several images on screen only through the Python notebook widget; the web app shows one source per page. | documentation | github.com/hms-dbmi/vizarr python/notebooks/spatial_transformations.ipynb (authors' notes) |
| Vitessce | Spatial transcriptomics | Visium / Visium HD | No: Reads Visium only after the user converts it with Scanpy to an AnnData Zarr store, as in the Vitessce Visium tutorial. | documentation | https://vitessce.io/docs/tutorial-visium/ |

| Tool | Group | Feature or file type | Limit or reason | Basis | Source |
| --- | --- | --- | --- | --- | --- |
| Vitessce | Spatial transcriptomics | Xenium | No: Reads Xenium only after the user converts it to SpatialData, as in the vitessce-python notebooks. | documentation | https://raw.githubusercontent.com/vitessce/vitessce/main/examples/configs/src/index.js ; https://api.github.com/repos/vitessce/vitessce-python/contents/docs/notebooks |
| Vitessce | Spatial transcriptomics | MERSCOPE | No: Reads MERFISH data only through SpatialData conversion; there is no MERSCOPE-folder loader. | documentation | https://raw.githubusercontent.com/vitessce/vitessce/main/examples/configs/src/index.js ; https://api.github.com/repos/vitessce/vitessce-python/contents/docs/notebooks |
| Vitessce | Sharing | Private sharing | No: Protected files need a host or portal that supplies a bearer token; vitessce.io and its hosting docs describe only public buckets. | documentation | Vitessce docs, view-config-js.md (requestInit) (authors' notes) |
| Minerva Story | Viewing | No channel limit | Yes (limit): Free channel mixing only in stories exported with per-channel rendering; older pre-rendered stories offer only author-made channel groups. | tested by hand (Nov 2026) | https://github.com/labsyspharm/minerva-story |
| Minerva Story | Viewing | Several datasets on screen | No: A multi-image grid needs a hand-edited exhibit file; Minerva Author always writes one image per story. | tested by hand (Nov 2026) | https://github.com/labsyspharm/minerva-author |
| TissUUmaps | Spatial transcriptomics | Visium / Visium HD | No: Reads Visium only as an AnnData .h5ad; no Space Ranger folder reader, and Visium HD is not mentioned. | documentation | https://tissuumaps.github.io/TissUUmaps-docs/docs/advanced/anndata.html |

| Tool | Group | Feature or file type | Limit or reason | Basis | Source |
| --- | --- | --- | --- | --- | --- |
| TissUUmaps | Spatial transcriptomics | MERSCOPE | No: No MERSCOPE reader is documented; the paper loaded a Vizgen MERFISH dataset as a table of points. | documentation | https://www.ebi.ac.uk/europepmc/webservices/rest/PMC10149187/fullTextXML |
| TissUUmaps | Single-cell and open formats | OME-Zarr | Yes (limit): Read by the TissUUmaps 4 beta (OME-Zarr 0.1 to 0.5); plate and bioformats2raw groups must be opened one image at a time. | documentation | github.com/TissUUmaps/TissUUmaps docs/supported-data/ome-zarr.md |
| TissUUmaps | Single-cell and open formats | SpatialData | Yes (limit): Opened as a project by the TissUUmaps 4 beta (4.0.0-beta.4); needs the store’s consolidated metadata. | documentation | github.com/TissUUmaps/TissUUmaps docs/supported-projects/spatialdata.md |
| TissUUmaps | Analysis | Computes clusters | Plugin or add-on: Clusters only through the Points2Regions plugin in TissUUmaps 3; the TissUUmaps 4 beta ships with no plugins. | tested by hand (Nov 2026) | https://tissuumaps.github.io/TissUUmaps-docs/ |
| TissUUmaps | Analysis | Gene expression plots | Plugin or add-on: Marker genes only through the Differential Gene Expression plugin, which displays Wilcoxon results computed beforehand with Scanpy and stored in the AnnData file. | tested by hand (Nov 2026) | https://tissuumaps.github.io/TissUUmaps-docs/ |
| TissUUmaps | Sharing | Private sharing | Yes (limit): Password protection (a login and password file) only on a self-hosted TissUUmaps 3 server, as documented for its Docker container; static TissUUmaps 4 has none. | documentation | https://tissuumaps.github.io/TissUUmaps-docs/docs/sharing/docker.html |
| OMERO.iviewer | Single-cell and open formats | OME-Zarr | Yes (limit): OME-Zarr can be imported into OMERO only with the command-line importer; IDR serves OME-Zarr. | documentation | https://omero.readthedocs.io/en/stable/sysadmins/limitations.html ; https://idr.openmicroscopy.org/about/ |

| Tool | Group | Feature or file type | Limit or reason | Basis | Source |
| --- | --- | --- | --- | --- | --- |
| OMERO.iviewer | Analysis | Analysis on a drawn region | Yes (limit): Region statistics come out only as a CSV export, and drawing needs a signed-in user with write access. | documentation | https://www.openmicroscopy.org/omero/iviewer/ (authors' notes) |
| OMERO.iviewer | Sharing | Publishable link | Yes (limit): Needs an IDR submission or your own OMERO server with the public user enabled; older IDR studies not in OME-Zarr no longer open. | tested by hand (Nov 2026) | https://idr.openmicroscopy.org/about/ |
| Samui Browser | Spatial transcriptomics | Xenium | Yes (limit): A Xenium reader exists only in the repository's preprocessing code, not in the README or paper; single transcripts are not shown. | documentation | https://github.com/chaichontat/samui/tree/main/loopy/spatial_io |
| Samui Browser | Spatial transcriptomics | CosMx | Yes (limit): A CosMx reader exists only in the repository's preprocessing code; the README and paper do not mention CosMx. | documentation | https://github.com/chaichontat/samui/tree/main/loopy/spatial_io |
| Samui Browser | Spatial transcriptomics | MERSCOPE | Yes (limit): No MERSCOPE reader; the repository's example script scripts/process_merfish.py builds a sample from Vizgen cell-by-gene and metadata files; MERFISH is shown as cells, not single transcripts. | documentation | https://www.ebi.ac.uk/europepmc/webservices/rest/PMC10936372/fullTextXML ; https://samuibrowser.com/ |
| Samui Browser | Single-cell and open formats | AnnData (.h5ad) | Yes (limit): Not read by the browser directly; AnnData is first converted into Samui's own format by the preprocessing scripts. | documentation | https://github.com/chaichontat/samui/tree/main/loopy/spatial_io |
| Samui Browser | Single-cell and open formats | SpatialData | Yes (limit): Not read by the browser directly; a spatialdata.py reader in the preprocessing code converts it first. | documentation | https://github.com/chaichontat/samui/tree/main/loopy/spatial_io |

| Tool | Group | Feature or file type | Limit or reason | Basis | Source |
| --- | --- | --- | --- | --- | --- |
| Samui Browser | Analysis | Analysis on a drawn region | Yes (limit): A drawn region gives only a count of spots or cells per label, plus CSV export; no statistics or expression comparison. | tested by hand (Nov 2026) | https://samuibrowser.com/ |
| CELLxGENE Explorer | Spatial transcriptomics | Visium / Visium HD | No: Reads Visium only as an AnnData .h5ad file; no Space Ranger folder reader. | documentation | https://github.com/chanzuckerberg/cellxgene (README: cellxgene launch <file>.h5ad) |
| CELLxGENE Explorer | Sharing | No server needed | No: No server only when CZI curates the dataset into CELLxGENE Discover; self-hosting the Explorer needs a Python server. | documentation | CZ CELLxGENE Discover docs, Contribute and Publish Data (authors' notes) |
| UCSC Cell Browser | Spatial transcriptomics | Visium / Visium HD | No: Visium spots (with the tissue image) are shown only after the user converts them to a Scanpy .h5ad or to cell coordinates and a matrix; no Space Ranger folder reader is documented. | documentation | https://cellbrowser.readthedocs.io/en/master/ui/visualization.html |
| UCSC Cell Browser | Spatial transcriptomics | MERSCOPE | No: MERFISH cells are shown only after the user converts them to cell coordinates and a matrix; no MERSCOPE reader is documented. | documentation | https://cellbrowser.readthedocs.io/en/master/ui/visualization.html |
| UCSC Cell Browser | Sharing | Private sharing | No: Only for datasets hosted by UCSC ('private dataset' box); such datasets are only hidden from the list, so anyone with the URL or dataset name can open them; there is no password or sign-in, and self-hosted copies have none. | documentation | https://cellbrowser.readthedocs.io (authors' notes) |
| QuPath | Spatial transcriptomics | Visium / Visium HD | Plugin or add-on: Not in QuPath itself; only through the third-party QuST extension, whose loaders have no automatic test. | documentation | https://github.com/huangch/qust ; https://arxiv.org/html/2406.01613v3 |

| Tool | Group | Feature or file type | Limit or reason | Basis | Source |
| --- | --- | --- | --- | --- | --- |
| QuPath | Spatial transcriptomics | Xenium | Plugin or add-on: Not in QuPath itself; only through the third-party QuST extension. | documentation | https://github.com/huangch/qust ; https://arxiv.org/html/2406.01613v3 |
| QuPath | Spatial transcriptomics | CosMx | Plugin or add-on: Not in QuPath itself; only through the third-party QuST extension. | documentation | https://github.com/huangch/qust ; https://arxiv.org/html/2406.01613v3 |
| Fiji / ImageJ | Analysis | Computes clusters | No: Clusters the pixels of a colour image by colour only (bundled Color Clustering, Weka k-means); no clustering of cells or gene expression. | tested (headless), 18 Nov 2026 | github.com/fiji/Trainable_Segmentation (unsupervised/Color_Clustering.java); https://imagej.net/plugins/tws/ |
| napari | Protein images | QPTIFF (Akoya) | Yes (limit): Opened as a plain TIFF by the built-in reader (builtins.yaml lists *.qptiff): no channel names, pixel sizes or pyramid; bioio-qptiff gives them. | documentation | napari v0.10.0 source: src/napari_builtins/builtins.yaml, io/_read.py |
| napari | Single-cell and open formats | AnnData (.h5ad) | Plugin or add-on: Reads AnnData only as a SpatialData table (spatialdata from_legacy_anndata) through the napari-spatialdata plugin. | documentation | https://github.com/scverse/napari-spatialdata ; https://spatialdata.scverse.org/projects/io/en/latest/api.html |
| napari | Analysis | Computes clusters | Plugin or add-on: Plugin only (napari-clusters-plotter: k-means, HDBSCAN and others on measured object features); core napari computes no clusters. | tested (scripted), 18 Nov 2026 | https://github.com/BiAPoL/napari-clusters-plotter |
| napari | Analysis | Analysis on a drawn region | Plugin or add-on: The measurement comes from a plugin (napari-skimage-regionprops); core napari measures nothing inside a drawn shape. | tested (scripted), 18 Nov 2026 | https://github.com/haesleinhuepf/napari-skimage-regionprops |

| Tool | Group | Feature or file type | Limit or reason | Basis | Source |
| --- | --- | --- | --- | --- | --- |
| Mantis Viewer | Analysis | Analysis on a drawn region | Yes (limit): A drawn region becomes a cell population that is plotted and exported; no statistical test. | documentation | https://candelbio.github.io/mantis-viewer/populations ; https://candelbio.github.io/mantis-viewer/plots |
| Loupe Browser | Viewing | Several datasets on screen | No: Linked windows show several views of one dataset; samples in an aggregate are switched with a dropdown, not shown together. | documentation | https://www.10xgenomics.com/support/software/loupe-browser/latest/release-notes/lb-release-notes ; https://www.10xgenomics.com/support/software/loupe-browser/latest/tutorials/assay-analysis/lb-visium-aggr |
| Xenium Explorer | Protein images | OME-TIFF | Yes (limit): Opens only pyramidal tiled OME-TIFF (the Xenium output or added post-Xenium images); other images must be converted first. | documentation | https://www.10xgenomics.com/support/software/xenium-explorer/latest/tutorials/inputs ; https://www.10xgenomics.com/support/software/xenium-explorer/latest/tutorials/xe-image-file-conversion |

| Tool | Group | Feature or file type | Limit or reason | Basis | Source |
| --- | --- | --- | --- | --- | --- |
| Xenium Explorer | Analysis | Computes clusters | No: clusters come precomputed from Xenium Onboard Analysis or are imported as a CSV; Xenium Explorer does not compute them. | documentation | https://www.10xgenomics.com/support/software/xenium-explorer/latest/tutorials/nav-cells ; https://www.10xgenomics.com/products/xenium-analysis |
| Xenium Explorer | Analysis | Analysis on a drawn region | Yes (limit): A drawn region gives counts, densities and mean intensities, but no clustering or differential expression. | documentation | https://www.10xgenomics.com/support/software/xenium-explorer/latest/tutorials/xe-selecting-multiple-regions-of-interest |
| inForm | Analysis | Computes clusters | No: Phenotypes come from a classifier trained by hand; no unsupervised clustering. | documentation | https://www.quanterix.com/wp-content/uploads/2026/01/inForm-Software-User-Guide-version-3.0.0.pdf |
| HALO | Analysis | Computes clusters | Plugin or add-on: Clustering (K-means, PhenoGraph) only in the separately licensed High Dimensional Analysis module, HALO 4.1 and later. | documentation | https://cdn.indicalab.com/wp-content/uploads/20251008130719/High-Dimensional-App-Note.pdf |
| HALO | Analysis | Gene expression plots | No: Heatmaps show image-derived protein or ISH marker features, in the High Dimensional Analysis module only; no gene-expression plots. | documentation | https://indicalab.com/news/halo-halo-ai-and-halo-link-4-3-features-and-functionalities |

| Tool | Group | Feature or file type | Limit or reason | Basis | Source |
| --- | --- | --- | --- | --- | --- |
| HALO | Sharing | Private sharing | Plugin or add-on: Private sharing only through HALO Link, a separate paid server product. | documentation | https://indicalab.com/halo-link/ |
| Visiopharm | Spatial transcriptomics | Visium / Visium HD | Yes (limit): Visium files are a listed import format, but how gene expression is shown is not documented. | documentation | https://cpwebapps.azurewebsites.net/docs/next/database/supported-image-formats (authors' notes) |
| Visiopharm | Analysis | Computes clusters | Plugin or add-on: Unsupervised clustering only in the Phenoplex module; its fully automatic mode handles up to 8 markers. | documentation | https://visiopharm.com/research-pathology-image-analysis-software/phenoplex-for-multiplexed-spatial-biology-images ; https://visiopharm.com/product-releases/visiopharm-software-updates-2025-02-1/ |
| Visiopharm | Analysis | Gene expression plots | No: Heatmap, t-SNE and histogram plots of protein markers and phenotypes only; no gene-expression plots, even for Visium data. | documentation | https://visiopharm.com/product-releases/visiopharm-software-updates-2025-02-1/ |
| Imaris | Viewing | No channel limit | Yes (limit): No software cap is stated, but the vendor says graphics cards usually show only about 8 channels at once. | documentation | https://imaris.oxinst.com/support/faqs |
| Imaris | Analysis | Computes clusters | No: Objects are classified with a Machine Learning filter trained by hand; no built-in unsupervised clustering. | documentation | https://imaris.oxinst.com/support/imaris-release-notes/11-0-0 |

| Tool | Group | Feature or file type | Limit or reason | Basis | Source |
| --- | --- | --- | --- | --- | --- |
| arivis Pro | Viewing | Several datasets on screen | Yes (limit): Split view works only for images imported into the same SIS document; documented only in the 2019 Vision4D 3.0 guide. | documentation | https://imb.uq.edu.au/files/31630/arivis%20Vision4D_Basics%20Guide_ver%203_0_May_2019-1.pdf |
| arivis Pro | Analysis | Computes clusters | No: Machine-learning classifiers must be trained by hand; no unsupervised clustering was found. | documentation | https://knowledge.zeiss.com/rms/en/arivis-pro/release-notes/arivis-pro-4-6 |
| arivis Pro | Sharing | Private sharing | Plugin or add-on: Private sharing only through arivis Hub DMS, a separate paid server product. | documentation | https://knowledge.zeiss.com/rms/en/arivis-hub-dms/using-arivis-hub-dms/data-management/sharing-a-project ; https://www.zeiss.com/microscopy/en/products/software/arivis-hub.html |
| napari | Protein images | OME-TIFF | Yes (limit): Opened as a plain TIFF through tifffile/imageio: no channel names, pixel sizes or pyramid; the full-resolution image loads into memory. OME-aware reading needs a plugin (bioio or napari-aicsimageio). | documentation | napari v0.10.0 source: src/napari_builtins/builtins.yaml, io/_read.py; pyproject.toml (napari[all]) |
| napari | Spatial transcriptomics | Visium / Visium HD, Xenium, CosMx, MERSCOPE, Stereo-seq | Plugin or add-on: No built-in reader; needs the spatialdata-io and napari-spatialdata plugins, which napari[all] and the installer do not include. spatialdata-io reads Stereo-seq 7.x only. | documentation | napari v0.10.0 source: src/napari_builtins/builtins.yaml, io/_read.py; pyproject.toml (napari[all]); spatialdata.scverse.org/projects/io; github.com/scverse/napari-spatialdata |

| Tool | Group | Feature or file type | Limit or reason | Basis | Source |
| --- | --- | --- | --- | --- | --- |
| napari | Single-cell and open formats | OME-Zarr | Plugin or add-on: The built-in zarr reader ignores OME metadata, refuses remote stores and opens only the first subgroup; proper reading is the separate napari-ome-zarr plugin. | documentation | napari v0.10.0 source: src/napari_builtins/builtins.yaml, io/_read.py; pyproject.toml (napari[all]); github.com/ome/napari-ome-zarr |
| napari | Single-cell and open formats | SpatialData | Plugin or add-on: Needs the napari-spatialdata plugin; the built-in zarr reader fails on a SpatialData store. | documentation | napari v0.10.0 source: src/napari_builtins/builtins.yaml, io/_read.py; pyproject.toml (napari[all]); github.com/scverse/napari-spatialdata |
| napari | Spatial transcriptomics | AVITI24 (Element) | Plugin or add-on: Element documents viewing its SpatialData store in napari only with the napari-spatialdata plugin. | documentation | https://docs.elembio.io/docs/cells2stats/spatial-data-object/ |
| Fiji / ImageJ | Single-cell and open formats | OME-Zarr | Yes (limit): File > Import > HDF5/N5/Zarr/OME-NGFF comes with Fiji (n5-ij, OME-NGFF 0.4 and 0.5); Bio-Formats in Fiji has no OME-Zarr reader. | documentation | github.com/fiji/fiji pom.xml (n5-viewer_fiji -> n5-ij -> n5-zarr); github.com/saalfeldlab/n5-ij |
| GeoMx DSP Analysis Suite | Analysis | Analysis on a drawn region | No: Regions are drawn on the instrument before collection; on the finished data the user can only select segments that already exist, not draw a new region. | documentation | GeoMx DSP Data Analysis User Manual MAN-10154-01 v2.5, p.11 |

| Tool | Group | Feature or file type | Limit or reason | Basis | Source |
| --- | --- | --- | --- | --- | --- |
| GeoMx DSP Analysis Suite | Sharing | Publishable link | No: Collaborators need the instrument's network or a VPN and an account on the instrument; there is no link a reader can open without an account. | documentation | GeoMx DSP Operation Guide for Service Providers (NanoString, Aug 2020), https://www.brukerspatialbiology.com/wp-content/uploads/WP_GeoMx_-DSP-Operation-Guide-for-Service-Providers.pdf |
| GeoMx DSP Analysis Suite | Sharing | No server needed | No: The study is served by the GeoMx instrument or an auxiliary server. | documentation | GeoMx DSP Operation Guide for Service Providers (NanoString, Aug 2020), https://www.brukerspatialbiology.com/wp-content/uploads/WP_GeoMx_-DSP-Operation-Guide-for-Service-Providers.pdf |
| Cirrocumulus | Spatial transcriptomics | Visium / Visium HD | Yes (limit): Visium only, read from the Space Ranger spatial folder; Visium HD is not read. | documentation and code | github.com/lilab-bcb/cirrocumulus (io_util.py) |
| Cirrocumulus | Spatial transcriptomics | Xenium | Yes (limit): Reads the cell-feature matrix and cell positions from the Xenium output folder; the morphology image is not shown. | code | github.com/lilab-bcb/cirrocumulus (anndata_dataset.py) |
| Cirrocumulus | Viewing | Several datasets on screen | No: Several datasets are merged into one; only several embeddings of the same dataset are shown side by side. | documentation and code | cirrocumulus.readthedocs.io (commands) |
| Cirrocumulus | Sharing | No server needed | Yes (limit): Only as a static website built with its own prepare_data command; private sharing by sign-in needs the server mode. | documentation | cirrocumulus.readthedocs.io (installation) |

| Tool | Group | Feature or file type | Limit or reason | Basis | Source |
| --- | --- | --- | --- | --- | --- |
| Latch Plots | Spatial transcriptomics | Xenium, CosMx, MERSCOPE | Yes (limit): Vendor output (CosMx, Xenium, Vizgen MERFISH) is first converted with Latch’s own Python library into AnnData, PMTiles and DuckDB files; the viewer opens the converted files. | documentation | blog.latch.bio (A Universal H5 Viewer for Spatial Biology) |
| Latch Plots | Analysis | Gene expression plots | Yes (limit): Genes are colored on the tissue and differential expression (including pseudo-bulk DESeq2) runs from the viewer, but no expression plot type is named; the volcano plots and heatmaps in the post are for chromatin accessibility. | documentation | blog.latch.bio (A Universal H5 Viewer for Spatial Biology) |
| Latch Plots | Sharing | No server needed | No: Runs only on Latch’s hosted cloud, shared by workspace role; data are not shared as plain files in storage. | documentation | wiki.latch.bio (workspace roles; data sharing) |
| Partek Flow | Analysis | Analysis on a drawn region | Yes (limit): Lasso, rectangle or ellipse selections are classified and their cells counted; differential expression is a separate task. | documentation | help.partek.illumina.com (Data Viewer) |
| Partek Flow | Viewing | No channel limit | No: Tissue images are single PNG, JPG or BMP backgrounds; multichannel images are not shown. | documentation | help.partek.illumina.com (Visium tutorial: view tissue images) |
| Partek Flow | Sharing | No server needed | No: Partek Flow is server software; collaborators need an account on the server. | documentation | help.partek.illumina.com (installation guide; access settings) |
| BioTuring SpatialX | Viewing | No channel limit | Yes: Protein channels are shown, and no channel limit is documented, as for HALO. | documentation | pypi.org/project/spatialx-connector (get_channel_names) |
| BioTuring SpatialX | Spatial transcriptomics | Atera | Yes: The product page says Atera data load straight into SpatialX (page checked 23 December 2026). | documentation | bioturing.com/spatialx |

| Tool | Group | Feature or file type | Limit or reason | Basis | Source |
| --- | --- | --- | --- | --- | --- |
| BioTuring SpatialX | Spatial transcriptomics | MERSCOPE | Yes (limit): Shown in a product-page example image (Vizgen MERSCOPE) and named as MERSCOPE folders in the connector source; the import steps are not public. | documentation | bioturing.com/spatialx |
| BioTuring SpatialX | Single-cell and open formats | SpatialData | Yes (limit): SpatialData Zarr, h5ad and RDS are named as submission technologies in the connector; the import steps are not public. | documentation | pypi.org/project/spatialx-connector (constants file, SpatialData technologies) |
| BioTuring SpatialX | Analysis | Analysis on a drawn region | Yes: Differential expression between two cell populations chosen with the cell selection tools. | documentation | bioturing.com/spatialx |
| BioTuring SpatialX | Sharing | Private sharing | No: The connector source names a share-with-group permission and workspace groups, but how private sharing works is not documented. | documentation | pypi.org/project/spatialx-connector |

Basis: tested by hand in November 2026, scored from documentation, run from scripts, or (SODA) checked against its code.

### Supplementary Figure 2

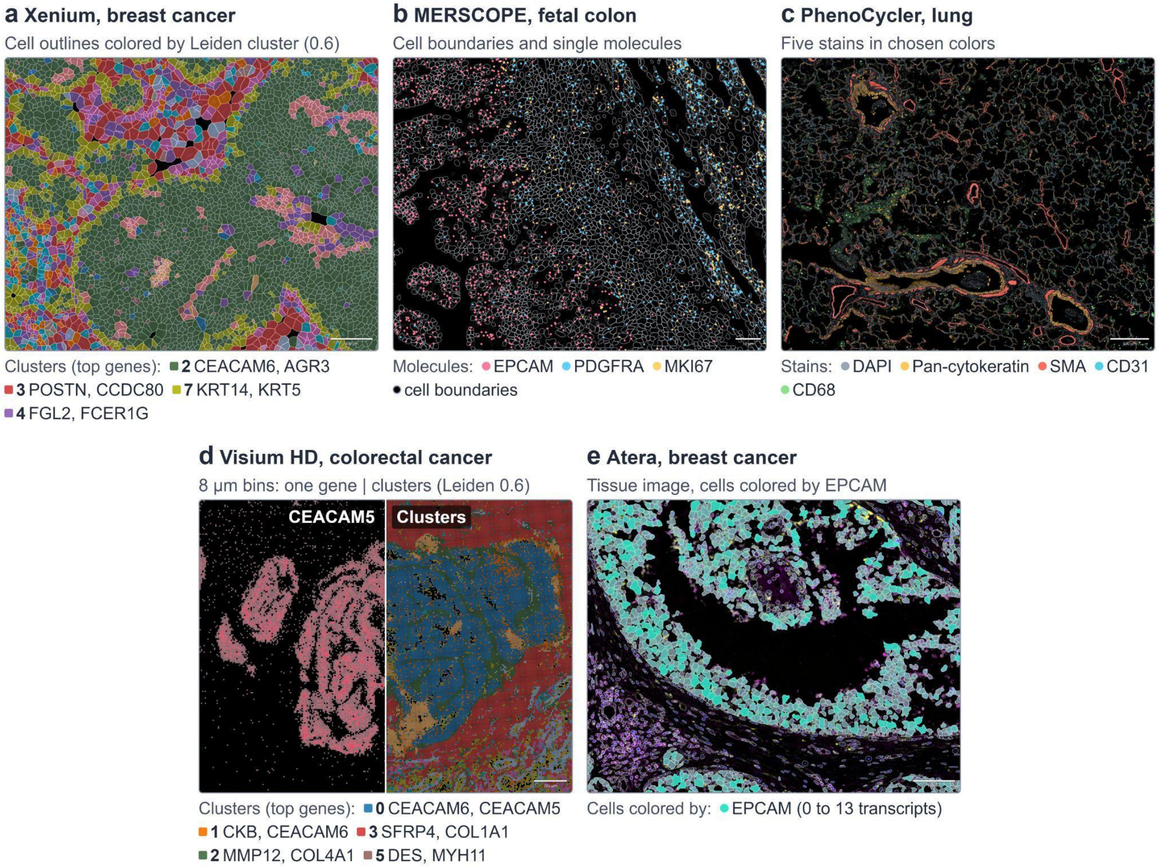



**Supplementary Figure 2.** Larger views of five public examples in SODA, showing segmentations and other colorings. (a) Xenium, human breast cancer (10x Genomics): segmented cell outlines colored by Leiden cluster at a tumor–stroma border; tumor is cluster 2. (b) MERSCOPE, human fetal colon (A. Antanaviciute): cell boundaries and every detected molecule of EPCAM (pink), PDGFRA (blue) and MKI67 (yellow). (c) PhenoCycler, human lung (HuBMAP): five stains, each in a color other than its default: DAPI (grey), pan-cytokeratin (yellow), SMA (red), CD31 (cyan) and CD68 (green). (d) Visium HD, human colorectal cancer (10x Genomics), 8 µm bins: the left half colored by CEACAM5 and the right half by Leiden cluster (cluster 0 is tumor). (e) Atera, human breast cancer (10x Genomics): cells colored by EPCAM, highest in the tumor ducts. Scale bars: a 100 µm, b 50 µm, c 500 µm, d 200 µm, e 100 µm. Green cluster colors in panels a and d were muted for legibility.

### Supplementary Figure 3

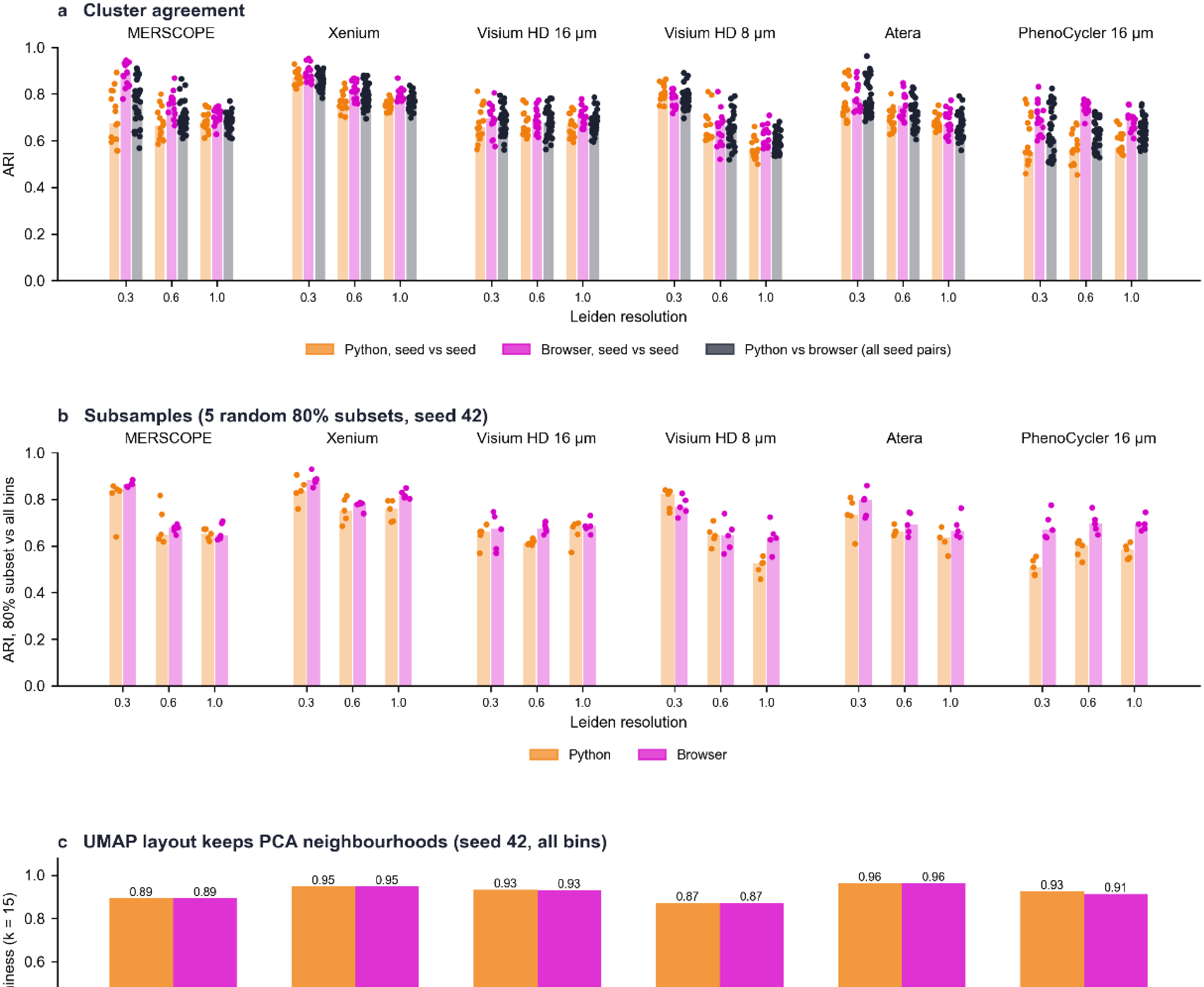

a Cluster agreement
MERSCOPE
Xenium
Visium HD 16 µm
Visium HD 8 µm
Atera
PhenoCycler 16 µm
ARI
1.0
0.8
0.6
0.4
0.2
0.0
0.3 0.6 1.0
0.3 0.6 1.0
0.3 0.6 1.0
0.3 0.6 1.0
0.3 0.6 1.0
0.3 0.6 1.0
Leiden resolution
Python, seed vs seed
Browser, seed vs seed
Python vs browser (all seed pairs)
b Subsamples (5 random 80% subsets, seed 42)
MERSCOPE
Xenium
Visium HD 16 µm
Visium HD 8 µm
Atera
PhenoCycler 16 µm
ARI, 80% subset vs all bins
1.0
0.8
0.6
0.4
0.2
0.0
0.3 0.6 1.0
0.3 0.6 1.0
0.3 0.6 1.0
0.3 0.6 1.0
0.3 0.6 1.0
0.3 0.6 1.0
Leiden resolution
Python
Browser
c UMAP layout keeps PCA neighbourhoods (seed 42, all bins)
iness (k = 15)
1.0
0.8
0.6
0.89 0.89
0.95 0.95
0.93 0.93
0.87 0.87
0.96 0.96
0.93 0.91

**Supplementary Figure 3.** Agreement between UMAP and Leiden clustering in SODA (browser) and in Python (umap-learn and leidenalg) on six public layers. (a) Adjusted Rand index (ARI) between runs of the same tool with different seeds (1 to 5 and 42), and between the two tools over all seed pairs, at Leiden resolutions 0.3, 0.6 and 1.0. (b) ARI between clusters of five random 80% subsets and of all bins (seed 42). (c) Trustworthiness (15 neighbors) of each UMAP layout relative to the principal components (seed 42, all bins). (d) Number of clusters, median and range over six seeds. (e) Drawn regions at resolution 0.6: the 10,000-bin sample used above 20,000 bins against clustering every bin with the same seed, and every bin against every bin with another seed (42 against 1 and 2); whole-section regions were cut to a seeded 50,000 bins. Bars are medians; dots are single comparisons. PhenoCycler-Fusion layouts and clusters were fitted on a seeded 200,000-square sample, SODA's default, with the other squares placed.

**Supplementary Table 2**. Preparing, opening and analyzing one public dataset per platform. Every dataset was prepared with the Prepare tab's code, run with Node.js.

| Platform | Dataset | Prepare (min) | Peak memory (GiB) | Export size | First view, cold (s) | First view, cold, 50 Mbit/s (s) | First view, second visit (s) | Downloaded to open (MB) | Most-expressed gene drawn (s) | Most-expressed gene drawn, 50 Mbit/s (s) |
|---|---|---|---|---|---|---|---|---|---|---|
| Visium HD | 10x Genomics human colorectal cancer (FFPE): 516,880 bins of 8 µm and 131,228 of 16 µm, 18,132 genes; H&E 75,250 × 48,740 px | 15.8 | 2.1 | 7.1 GB | 1.5 | 3.3 | 0.4 | 13.5 | 0.3 | 0.8 |
| Xenium * | 10x Genomics human breast cancer, replicate 1: 167,780 cells, 313 genes, 42.6 M transcripts (34.4 M with QV ≥ 20); 35,416 × 25,778 px | 4.9 | 1.2 | 429 MB | 1.3 | 3.2 | 0.3 | 6.4 | 0.1 | 0.5 |

| | | | | | | | | | | |
|---|---|---|---|---|---|---|---|---|---|---|
| CosMx | NanoString human lung (Lung9_Rep1), 20 fields of view: 91,972 cells, 26 M transcripts | 2.5 | 1.1 | 479 MB | 1.5 | 3.4 | 0.4 | 6.0 | 0.1 | 0.3 |
| MERSCOPE | One region (Zenodo 19450420): 65,029 cells, 2.35 M transcripts, no images | 0.4 | 0.9 | 36 MB | 1.3 | 2.9 | 0.3 | 3.8 | 0.1 | 0.2 |
| Stereo-seq | STOmics whole mouse brain chip C04042E3: bins of 20, 50 and 100 + 130,588 cells | 11.8 | 2.1 | 6.5 GB | 1.5 | 3.4 | 0.5 | 14.5 | 0.4 | 1.7 |
| GeoMx DSP | Spatial Organ Atlas mouse embryo (E11): 2 scans, 84 areas of interest, whole transcriptome | 1.4 | 0.6 | 147 MB | 1.4 | 3.1 | 0.4 | 4.6 | 0.0 | 0.1 |
| PhenoCycler-Fusion | HuBMAP human lung (HBM274.QXJB.759), whole scan: 46 channels, 36,480 × 37,440 px, 14.2 GB QPTIFF | 28.8 | 2.6 | 3.9 GB | 1.8 | 4.8 | 0.8 | 20.5 | 0.8 | 3.5 |
| Atera | 10x Genomics Atera preview, human breast cancer (FFPE), whole-transcriptome panel: 170,057 cells, 18,028 genes, 624.1 M transcripts; 46,543 × 28,048 px | 61.8 | 1.5 | 6.8 GB | 1.5 | 3.8 | 0.4 | 9.1 | 0.1 | 0.4 |

| | | | | | | | | | | |
|---|---|---|---|---|---|---|---|---|---|---|
| Element AVITI24 | Element Biosciences Teton Atlas, optical pooled screening (A549 cells), WHTF-1078: 385,666 cells, 50 proteins, 109.0 M polonies, 6 stains; 50,400 × 15,040 px | 10.6 | 2.3 | 2.1 GB | 1.5 | 3.4 | 0.4 | 9.8 | 0.1 | 1.1 |

| Drawn region (Visium HD, 8 µm bins) | UMAP (s) | UMAP + Leiden (s) | Computed on |
|---|---|---|---|
| 1,000 bins | 1.4 | 1.7 | every bin |
| 10,000 bins | 6.5 | 7.1 | every bin |
| 50,000 bins | 7.7 | 8.6 | UMAP on a 10,000-bin sample, other bins placed |

All rows: SODA 0.12.0 on one workstation (Intel Core i7-12700K, 20 logical CPUs, 96 GB of memory, NVIDIA GeForce RTX 4090), data on its local disk. Preparing: the Prepare tab's code run from the command line with Node.js, one run per dataset, JPEG tiles with the whole-section UMAP and Leiden on; peak memory is the operating system's maximum resident memory of the Node.js process. Opening: headless Chromium against a local server that answers like cloud storage, median of 5 runs; 50 Mbit/s = Chrome DevTools network emulation at 50 Mbit/s down, 10 Mbit/s up and 20 ms latency; cold = a fresh browser; second visit = the same browser again; downloaded = all bytes fetched to open the dataset. Most-expressed gene: the gene with the most counts. Draw a region: median of 3 runs, circles holding about 1,000, 10,000 and 50,000 bins on the Visium HD 8 µm layer. * Xenium was prepared from the raw 10x Genomics output (Xenium Onboard Analysis 1.0.1) with SODA 0.12.1, which fixed the Prepare tab's reading of that older output.
